# Functional stratification of *GRIN* variants reveals context-dependent NMDA receptor dysfunction

**DOI:** 10.64898/2026.12.15.774283

**Authors:** Laia López-Herranz, Alba Rejano-Bosch, Sergi Soldevila, Àngels Garcia-Cazorla, Mireia Olivella, Xavier Altafaj

**Affiliations:** Department of Biomedicine, School of Medicine and Health Sciences, Institute of Neurosciences, University of Barcelona, Barcelona 08036, Spain; Agustí Pi i Sunyer Biomedical Research Institute (IDIBAPS), University of Barcelona, Barcelona 08036, Spain; Neurometabolic Unit and Synaptic Metabolism Laboratory. Neurology Department. CIBERER and MetabERN. Sant Joan de Déu (SJD) Children’s Hospital, Barcelona, Spain; Department of Biosciences, Faculty of Sciences and Technology, University of Vic-Central University of Catalonia, Vic, Barcelona 08500, Spain; Institute for Research and Innovation in Life and Health Sciences (IRIS-CC), University of Vic-Central University of Catalonia, Vic, Barcelona 08500, Spain

**Keywords:** GRIN-related disorders, NMDA receptor, functional stratification, precision medicine, channelopathies

## Abstract

Disease-associated variants of *GRIN* genes encoding *N*-methyl-D-aspartate receptor (NMDAR) subunits, are increasingly recognized as primary causes of neurodevelopmental disorders, epilepsy, intellectual disability, autism spectrum disorder, and movement disorders. Although genomic sequencing has facilitated rapid identification of disease-associated variants, clinical interpretation remains challenging because pathogenicity alone does not predict the molecular consequences of individual mutations or their potential therapeutic implications.

In this study, we structurally and functionally characterized eleven *GRIN de novo* variants identified in patients with GRIN-related disorders, including six *GRIN2A*, four *GRIN2B*, and one *GRIN1* variants. Computational modeling was initially employed to predict the structural changes provoked by GRIN missense mutations, and was further evaluated functionally.

Recombinant NMDARs were heterologously expressed in cell lines (COS7 and HEK293T, for surface expression and electrophysiological studies, respectively). Variant effects were evaluated, as in previous studies, under mutant GRIN homozygosity. In addition, the *GRIN1* variant was characterized in a gene-dosage manner (heterozygosis vs. homozygosis) as well as on a NMDAR subtype-manner, assessing GluN1 variant assembly with either GluN2A or GluN2B subunits, to investigate the influence of receptor context on functional outcome. Functional analyses revealed substantial heterogeneity in molecular phenotypes, including loss-of-function, gain-of-function, and mixed-effect mechanisms. Importantly, GRIN1 variant characterization revealed a context-dependent functional behavior, with differences observed between homozygous and heterozygous expression conditions. Furthermore, the consequences of the GRIN1 variant showed an influence by the associated GluN2 subunit type, indicating the need to implement receptor subtype-specific effects for specific *GRIN* variants.

Our findings reveal that, beyond the conventional stratification pipelines, functional annotation of *GRIN* variants can benefit from considering both allelic and receptor subunit context. The results support a multidimensional framework for variant classification that extends beyond conventional pathogenicity assessments and may facilitate more precise molecular diagnoses and future mechanism-based therapeutic strategies for GRIN-related disorders.

## BACKGROUND

The implementation of high-throughput genomic sequencing has transformed the diagnosis of rare neurodevelopmental disorders, leading to the identification of a growing number of genetic variants associated with inherited disorders. In particular, a new genetically-defined group of developmental disorders primarily affecting ionotropic glutamatergic receptors *N*-methyl D-aspartate (NMDARs), the so-called GRIN-related disorders (GRD) has been identified [1–3]. Within this group, variants in *GRIN1*, *GRIN2A*, and *GRIN2B* are now recognized as major causes of a spectrum of genetic disorders characterized by developmental delay, intellectual disability, epilepsy, autism spectrum disorder, and movement abnormalities. Despite increasing diagnostic yields, the functional outcomes of newly identified *GRIN* variants remains a major bottleneck for medical decision-making, towards personalized medicine.

A fundamental concept emerging from studies of GRIN-related disorders is that pathogenic variants can affect receptor function through multiple and complex mechanisms [4,5]. Individual variants may converge on receptor hypofunction, by different mechanisms, such as impaired channel gating, reduction of coagonists sensitivity, decreased NMDAR surface trafficking, among others. Conversely, other GRIN variants may enhance receptor activation, slower deactivation kinetics, increase agonist potency, and/or display a decreased Mg^2+^ blockade, resulting in receptor hyperfunction. Consequently, the designation of a variant as pathogenic does not necessarily predict its physiological consequences nor indicate the most appropriate therapeutic approach.

This limitation is particularly relevant as precision medicine strategies are increasingly being considered for GRIN-related disorders. Pharmacological interventions that modulate NMDAR signaling may produce different outcomes depending on the direction and magnitude of the underlying functional defect. Functional characterization has therefore become an essential component of variant interpretation and an increasingly important bridge between genomic diagnosis and clinical decision-making.

To date, most *GRIN* variants stratification studies relied on the heterologous expression of GRIN variants, particularly in mammalian HEK293T cell line and in Xenopus oocytes, which represent robust platforms for the characterization of receptor properties under controlled experimental conditions. However, several important aspects of receptor biology remain incompletely addressed in conventional functional stratification experimental pipelines. First, most of these studies have characterized *GRIN* variants in a homozygous configuration despite the fact that GRIN-related disorders individuals are heterozygous carriers of *de novo GRIN* mutations. Second, the impact of receptor composition is rarely considered systematically, particularly for *GRIN1* variants, whose encoded GluN1 subunit (two obligatory subunits of the heterotetrameric NMDARs) participates in multiple NMDAR assemblies, throughout the developing and mature brain. Taken together, both the genetic dosage (monoallelic *vs*. biallelic) and GluN subunits combinations (NMDAR subtypes) need to be considered for a more comprehensive characterization of the pathophysiological impact of *GRIN* variants.

To address these limitations, we performed a functional characterization of eleven *de novo* variants identified in individuals with GRIN-related neurodevelopmental disorders, comprising six *GRIN2A*, four *GRIN2B*, and one *GRIN1 de novo* variants identified in GRD paediatric patients. Using recombinant NMDAR expression in HEK293 cells, we performed a multidisciplinary characterization of *GRIN* variants (combining computational and experimental pipelines), followed by a pioneer approach to annotate a *de novo GRIN1* variants considering the gene-dosage (homozygous *vs.* heterozygous conditions) and NMDAR subtype (e.g. functional consequences of *GRIN1* variants in receptors containing either GluN2A or GluN2B subunits) effects.

Beyond the functional stratification of novel *GRIN* variants, our findings demonstrate that the functional consequences of disease-associated *GRIN* variants are highly dependent on experimental context and highlight the importance of incorporating allelic composition and receptor subtype into variant interpretation frameworks. These results support a multidimensional approach to functional annotation that may improve molecular diagnosis, facilitate patient stratification, and ultimately contribute to the development of mechanism-based therapeutic interventions for GRIN-related disorders.

## METHODS

### Structural modeling

Structural models of the GluN1/GluN2B receptor were built from two cryo-EM structures of the human GluN1/GluN2B heterotetramer [6]: an open-channel structure (PDB 9OOR, 3.15 Å) and a non-active, closed-channel structure (PDB 9OOS, 3.03 Å). Internal segments not resolved in the maps (114–115 residues per model, including the M1–M2 linkers) and missing side-chain atoms were rebuilt from the UniProt sequences of GluN1 (Q05586) and GluN2B (Q13224) with PDBFixer 1.12. Terminal regions absent from the templates, including the intracellular C-terminal domains, were not modelled, so that these models span GluN1 residues 25–841 and GluN2B residues 34–845.

Models of the GluN1/GluN2A receptor were built in the same way from two cryo-EM structures of the rat receptor [7]: an open-channel structure (PDB 9C7C, 3.1 Å) and a closed-channel structure (PDB 9C7Q, 4.05 Å). The template chains were aligned to the human sequences of GluN1 (Q05586) and GluN2A (Q12879) and renumbered accordingly. The pre-M4 and M1–M2 linkers were rebuilt with Modeller10.8 [8], the M1–M2 linkers of the closed model being transferred from the open model after superposition of the flanking residues. A Mg² ion was placed at the channel blocking site of the open conformations from PDB 9IYP [9] for the GluN1/GluN2B models and PDB 9OBV [10] for the GluN1/GluN2A models. Steroid modulators and lipids were removed and glutamate and glycine were kept. In the GluN1/GluN2B models the rebuilt segments were first relaxed by energy minimization and 10 ps of simulated annealing under harmonic restraints on all experimentally resolved heavy atoms. Every model was then energy-minimized with OpenMM 8.6 [11], the Amber ff14SB force field [12] and the GBn2 implicit-solvent model [13], under weak harmonic restraints of 1 kcal mol ¹ Å ² on the backbone.

Each missense variant was introduced into both copies of the corresponding subunit (GluN1, chains A and C; GluN2A or GluN2B, chains B and D) with the mutagenesis tool of PyMOL 3.2, open-source build (The PyMOL Molecular Graphics System, Version 3.2, Schrödinger, LLC), selecting the rotamer of lowest steric strain and retaining the backbone of the parent model. Each mutant was then minimized locally with the same force field and solvent model, allowing residues within 8 Å of the substituted positions to move in the GluN1/GluN2B models and within 6 Å in the GluN1/GluN2A models, with all atoms within 14 Å included and held fixed. Because the GluN1 variant is carried by two copies of the subunit, a heterozygous model was built in each background by reverting one of the two substituted subunits to the wild-type residue, with the same rotamer selection and without further minimization, so that the two conditions could be compared in the same receptor. Wild-type and mutant models were compared in PyMOL, polar contacts being defined as donor–acceptor distances of 3.5 Å or less and the relative solvent accessibility of a side chain as its solvent-accessible surface within the receptor divided by the value obtained for the isolated residue.

### Plasmids

The expression plasmids for rat GluN1, GFP-GluN2A and GFP-GluN2B were kindly provided by Dr. Vicini. Nucleotide changes for the production of *GRIN* variants were achieved by oligonucleotide-directed mutagenesis, using the QuickChange II XL site-directed mutagenesis kit according to the manufacturer’s instructions (Stratagene), and verified by Sanger sequencing.

### Cell Culture and Transfection

HEK-293T and COS-7 cell lines were obtained from the American Type Culture Collection and maintained at 37 °C in Dulbecco’s modified Eagle’s medium (DMEM), supplemented with 10% fetal calf serum and antibiotics (100 units/mL penicillin and 100 mg/mL streptomycin) and D-2-amino-5-phosphonopentanoic acid (D-AP5, Abcam; 0.5–1 mM final concentrations, for HEK-293T and COS-7 cells, respectively) to avoid excitotoxicity. Transient expression of NMDARs in HEK-293T cells was achieved with polyethylenimine (PEI)-based transfection methods, and NMDAR-mediated currents were recorded 24 h after transfection. COS-7 cells were transfected with Lipofectamine^TM^2000 (Invitrogen) following the manufacturer’s instructions, and cells were fixed 24 h post-transfection for further immunofluorescence analysis. Cells were transfected with equimolar amounts of GluN1 and GFP-GluN2A/GluN2B subunits (1:1) for immunofluorescence experiments and using a 1:2 (GluN1:GluN2) ratio for electrophysiological recordings.

### Immunofluorescence Analysis of NMDAR Surface Expression in COS-7 Cells

Transiently transfected COS-7 cells were washed in PBS and fixed with 4% paraformaldehyde. Surface expression of NMDARs was achieved by immunolabeling the extracellular GFP tag (GFP cloned in-frame within GluN2 subunits ATD) and incubating with anti-GFP antibody (Clontech) for 1 h at RT, under non-permeabilizing conditions. After washing, cells were incubated with anti-rabbit IgG-Alexa555 secondary antibodies (Life Technologies), for 1 h at RT. The total amount of GFP-tagged GluN subunits was detected by the GFP endogenous fluorescent signal emitted by GFP-GluN2A/GluN2B constructs.

Coverslips were mounted in ProLong antifade mounting medium with DAPI (Thermo Fisher Scientific) and images were acquired in a Leica AF6000 FX Wide Field Fluorescence Microscope (63 × /1.6 N.A. immersion oil objective).

### Electrophysiological Recordings of NMDAR Mediated Whole Cell Currents in HEK 293T Cells

Whole cell patch clamp experiments were performed 24 h after transfection, perfusing HEK 293T cells continuously with extracellular physiological bath solution containing (in mM): 140 NaCl, 5 KCl, 1 CaCl_2_, 10 glucose, and 10 HEPES, adjusted to pH 7.45 with NaOH. Glutamate 1 mM (Sigma-Aldrich) and glycine 50 μM (Tocris) were co-applied for a 5 s period of time by piezoelectric translation (P-601.30; Physik Instrumente) of a theta-barrel application tool fabricated from borosilicate glass (2.0 mm o.d.;Harvard Apparatus) and the activated currents were recorded in the whole-cell configuration at a holding potential of −60 mV, acquired at 5 kHz and filtered at 2 kHz by means of an Axopatch 200B amplifier, Digidata 1440A interface, and pClamp10 software (Molecular Devices Corporation).

Electrodes were made from borosilicate glass (1.5 mm o.d., 0.86 mm i.d., Harvard Apparatus), pulled with a P-97 horizontal puller (Sutter instruments) and displayed resistances of typically 2– 4 MΩ when filled with intracellular pipette solution containing (in mM): 140 CsCl, 5 EGTA, 4 Na_2_ATP, 0.1 Na_3_GTP, and 10 HEPES, adjusted to pH 7.25 with CsOH. Glutamate plus glycine evoked currents were expressed as current density (-pA/pF; maximum current divided by capacitance measured from the amplifier settings) to circumvent the putative differences derived from distinct cell sizes between cells. The kinetics of deactivation and desensitization of the NMDAR responses were determined by fitting the glutamate/glycine-evoked responses at Vm−60 mV to a double-exponential function in order to determine the weighted time constant (τ_w,des_).

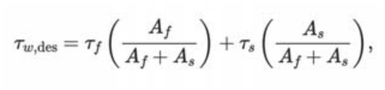

where Af and τ_f_ are the amplitude and time constant of the fast component of desensitization and As and τ_s_ are the amplitude and time constant of the slow component of desensitization.

### Statistical Analysis

Comparison between experimental groups was evaluated using Prism9 (GraphPad Software, Inc.,), applying for cell surface expression experiments, either a non-parametric Kruskall-Wallis test or a parametric Student’s *t* test. Mann-Whitney U-test (non-parametric data) was used to statistically analyze electrophysiological recordings parameters. Data are presented as the mean +/-SEM from at least three independent experiments.

## RESULTS

### GRIN2A Variants

We investigated six *de novo GRIN2A* variants provoking amino acid substitutions distributed across distinct structural and functional domains of the GluN2A subunit: Cys456Arg, Ser554Asn, Val563Leu, Trp606Arg, Ser644Cys, and Gly664Ser (Figures 1 and 2). To determine their functional consequences, we combined structural modeling with the assessment of receptor surface expression and electrophysiological properties, including peak current amplitude, desensitization, deactivation, and steady-state current. This integrated approach allowed us to predict the structural consequences and to characterize the functional impact of each variant on NMDAR activity, that could be underlying GRD clinical manifestations.

#### GluN2A-Cys456Arg

C456 lies in the S1 lobe of the GluN2A ligand-binding domain, where it forms a disulfide bond with C436 within a doubly cross-linked module that also includes the C429–C455 pair (Figs. 1,2). Accordingly, mutation to arginine results on a break of this disulfide bond. Moreover, it introduces a long, positively charged side chain that presents a steric clash with Leu477 residue and a new interaction with Thr410 residue. Together, these two effects provoke an important local structural distortion of the ligand-binding domain. Since the ligand-binding domain must undergo a defined clamshell closure upon agonist binding and transmit this movement to the transmembrane domain, such a distortion is predicted to compromise binding or the conformational transition that follows it, while leaving the pore unaffected. The functional data are consistent with this and further specify the defect. Surface expression of C456R-containing receptors was largely preserved and not significantly different from wild type (92 %), showing that the subunit still folds sufficiently to assemble with GluN1 and reach the plasma membrane at normal receptors surface density (Fig. 3A). Peak current amplitude, by contrast, was dramatically reduced (>1% normalized peak current, compared to wildtype NMDARs), and the residual currents were too small to determine the steady-state current, the desensitization and deactivation kinetics (Fig. 3B,C). Overall, these data indicate that GluN2A-C456R subunit-containing NMDARs result in a loss-of-function.

**Figure 1.**
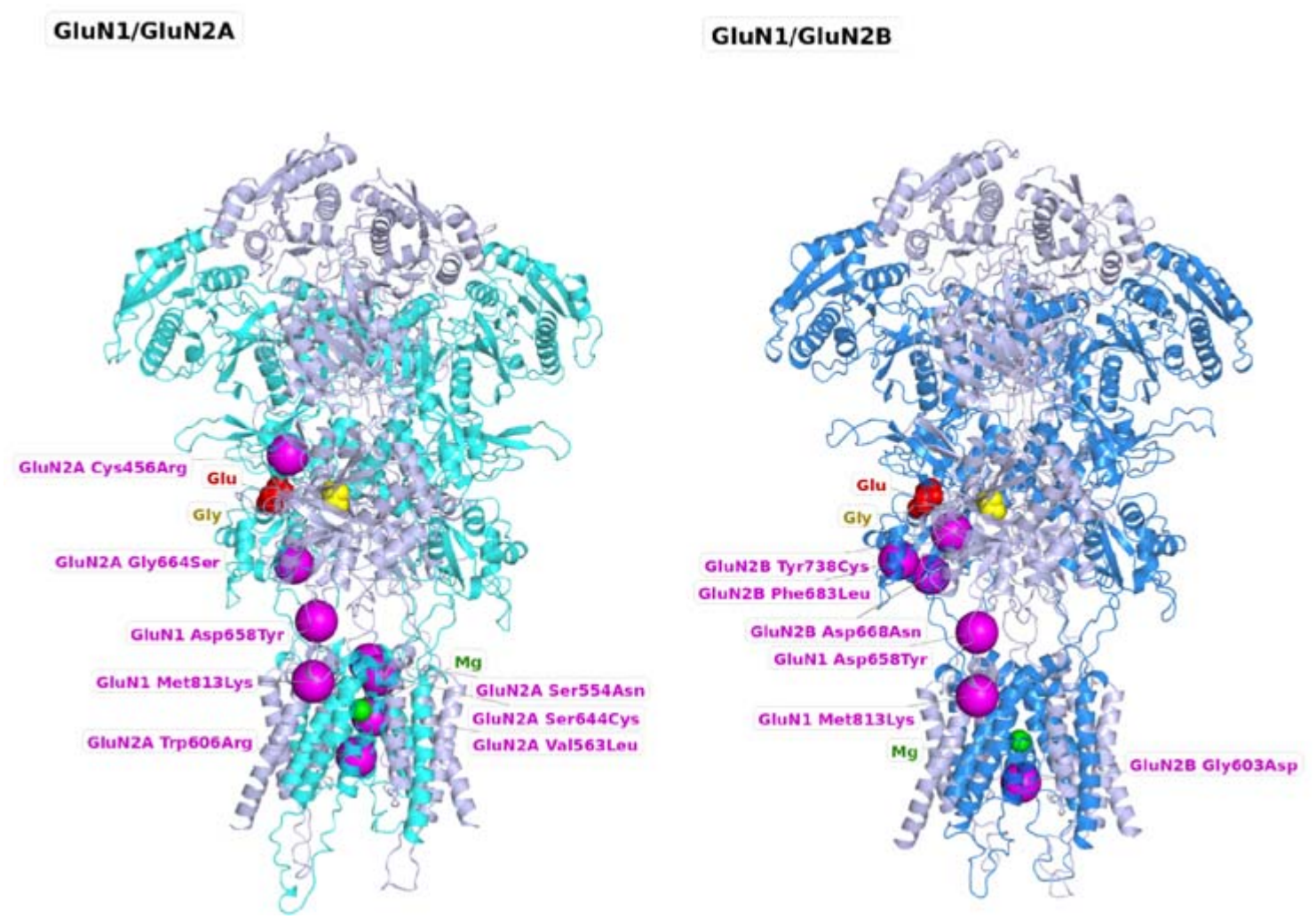
Spatial location of *de novo GRIN* missense variants within the full NMDAR structure. *GRIN* variants characterised in this study were mapped onto the molecular models of the two diheteromeric receptors. *Left*, GluN1/GluN2A diheteromeric receptor; *Right*, GluN1/GluN2B diheteromeric receptor. GluN1 subunits are shown in light blue, GluN2A in cyan and GluN2B in marine blue, as cartoons. Each variant position is marked by a magenta sphere on its Cα atom. Agonists are shown as spheres (glutamate: red sphere, within the GluN2 ligand-binding domain; glycine: yellow sphere, within the GluN1 ligand-binding domain), together with a Mg^²⁺^ ion (green sphere) at the channel blocking site.

**Figure 2.**
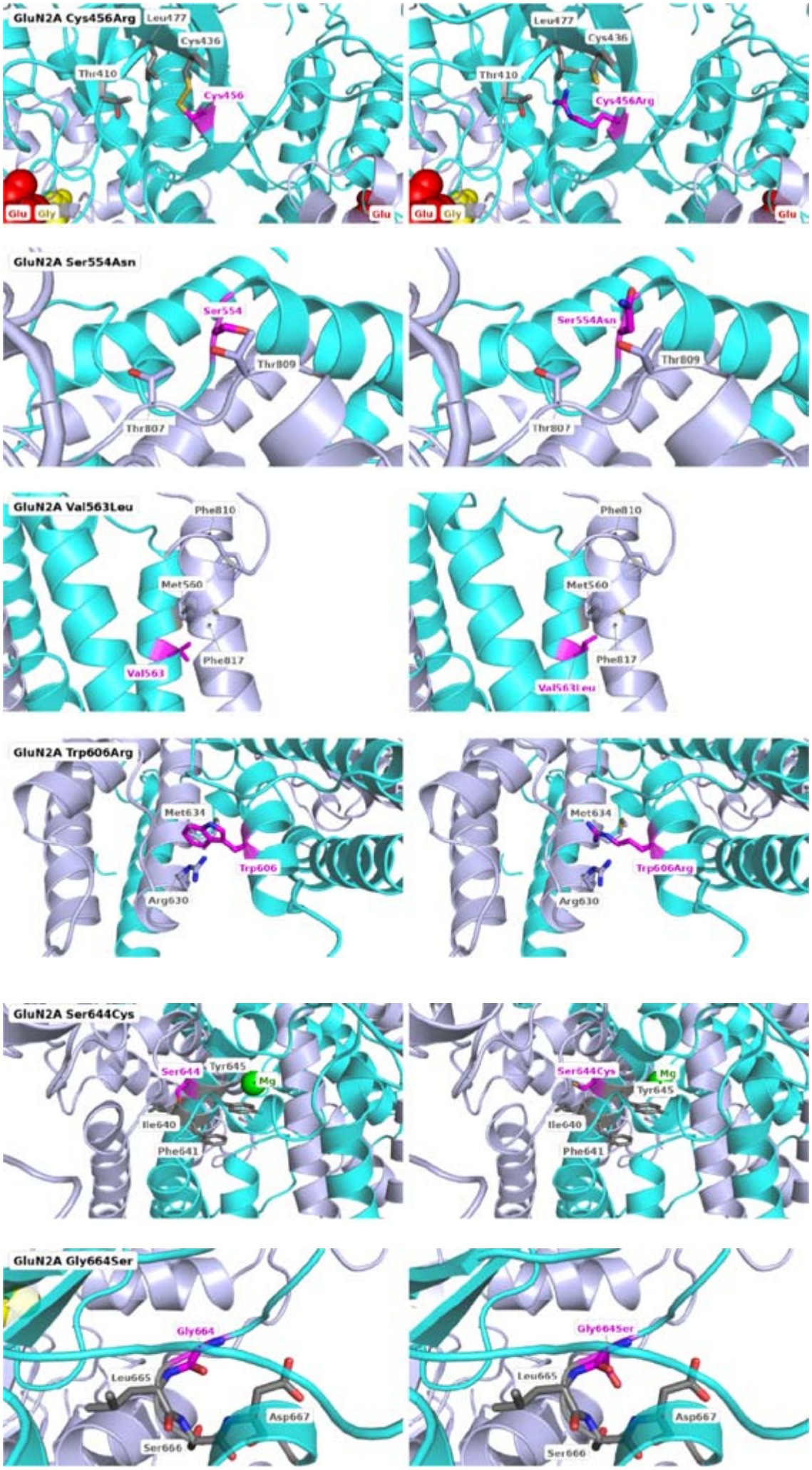
Structural models of *de novo* missense GluN2A variants. Molecular models of diheteromeric GluN1/GluN2A receptors showing amino acid substitutions local topology. *Left panels*, wildtype NMDA receptor topological domain surrounding the amino acid of origin; *Right panels*, NMDAR topological domain surrounding the amino acid substitution. Within each pair of models, the conformation (open conformation, “open”; closed conformation, “closed”) depicted was selected to illustrate the structural impact of the different *GRIN* variants. For each set of panels, the orientation, zoom and clipping are identical, allowing direct comparison between wildtype and mutant topological domains changes. Rows (top to bottom): Cys456Arg (closed), Ser554Asn (open), Val563Leu (closed), Trp606Arg (open), Ser644Cys (open) and Gly664Ser (closed). GluN1 subunits are shown in light blue and GluN2A subunits in cyan, as cartoons. Side chains are displayed as sticks and coloured by element (oxygen red, nitrogen blue, sulfur yellow), with magenta carbon atoms at the variant position and grey carbon atoms for the surrounding GluN2A residues; surrounding GluN1 residues (Thr807 and Thr809 in Ser554Asn, Phe817 in Val563Leu, Arg630 and Met634 in Trp606Arg) keep the light blue of their subunit. Glycine 664 is marked by a magenta sphere on its Cα atom. Bound ligands are shown as spheres: glutamate in red, glycine in yellow and Mg^²⁺^ in green. Labels follow the same code: magenta for the variant position, grey for the surrounding residues, and red, yellow and green for glutamate, glycine and Mg^²⁺^ respectively.

**Figure 3.**
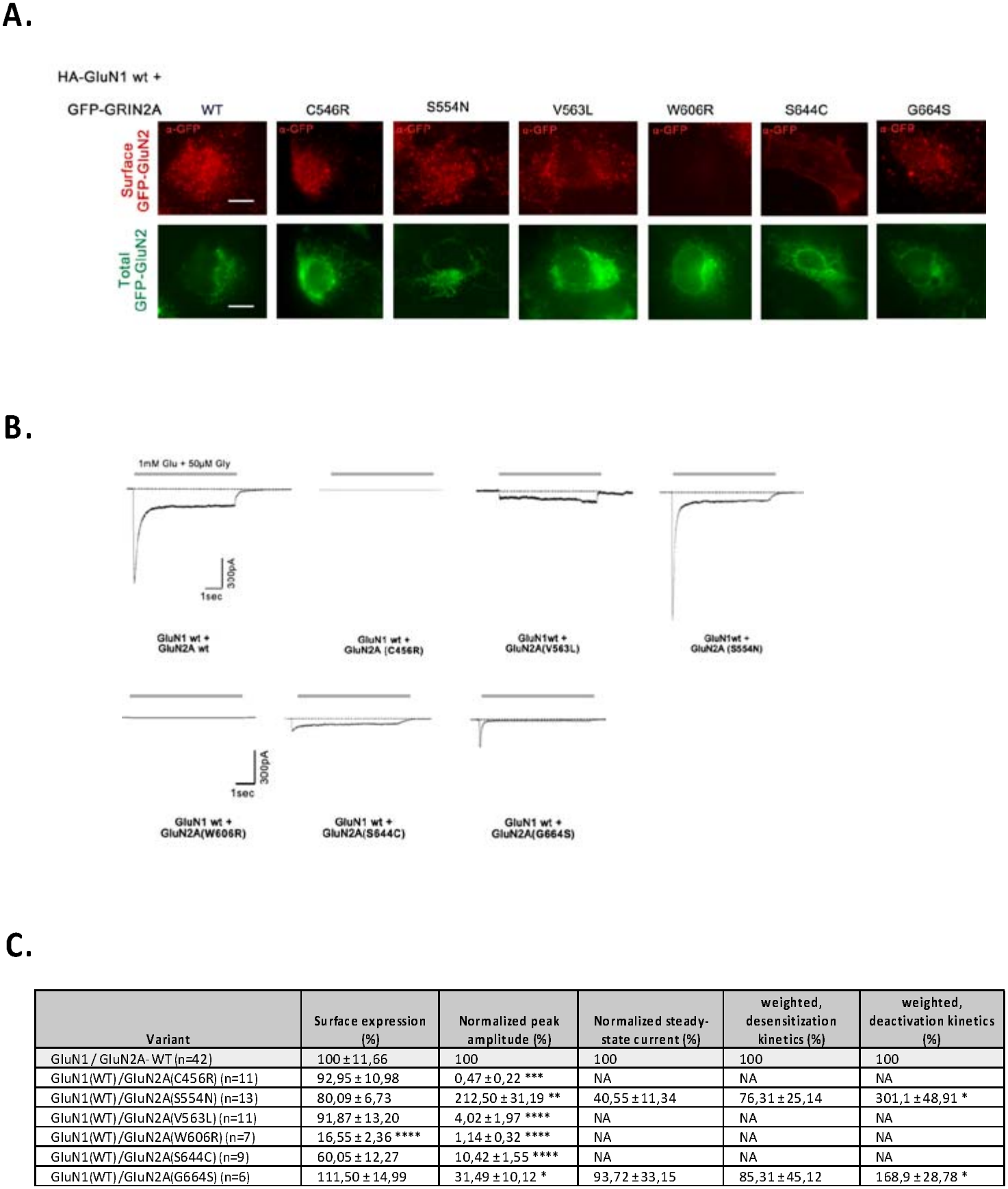
Experimental functional annotation of *de novo GRIN2A* missense variants. **A**, Representative images of immunofluorescence detection of surface trafficking of GluN2A genetic variants. Transfected COS-7 cells heterologously expressing GFP-GluN2A subunits (green channel, intracellular expression) were immunostained and surface expression of mutant GluN2A labeled (red channel). **B**, Representative electrophysiological traces of NMDAR-mediated currents in HEK-293T cells transfected with wildtype GluN1 and mutant GluN2A. **C**, Summary of functional annotations of *GRIN2A* missense variants. Data representing relative (compared to wildtype receptors) mean +/-SEM. ns, non-significant statistical difference; * P < 0.05, ** P < 0.01, *** P < 0.001; ND, not detectable; NA, not assigned.

#### GluN2A-Ser554Asn

S554 lies immediately before the first transmembrane helix of GluN2A, within the pre-M1 region, a short amphipathic helix placed in parallel to the membrane plane, and forms a collar around the channel that contributes to stabilizing its closed state (Figs. 1,2). Structural modeling indicates that this residue is oriented towards M4 of the adjacent GluN1 subunit, without performing any contact and also facing the lipid bilayer. Mutation to asparagine introduces a longer side chain interacting with GluN1-Thr809 residue, exclusively, in the open state. Thus, Ser554Asn does not perturb the pre-M1 collar indiscriminately: it adds a cross-subunit contact that selectively stabilizes the open conformation of the receptor. A receptor whose open state is stabilized in this way is expected to have a higher ion conductance and slower closing rate, with no effect on folding, assembly or surface trafficking and docking. The functional data are consistent with this prediction. Surface expression was essentially preserved (80% of wildtype; Fig. 3A), excluding any relevant contribution of altered folding, assembly or trafficking, while peak current amplitude was significantly increased (212% compared to wildtype; Fig. 3B,C). Deactivation was prolonged (301%), while the steady-state fraction of the current and the desensitization rate were unchanged. Overall, the strong increase in the normalized peak amplitude and the slower deactivation rate evidence that GluN2A-Ser554Asn variant results in a gain of function.

#### GluN2A-Val563Leu

V563 lies within the first transmembrane helix (M1) of GluN2A, one of the most lipid-exposed helices of the receptor (Figs. 1,2). In our structural models, Val563 residue do neither make contact with the other helices nor with the neighbouring GluN subunit. The residue that occupies the interface with the GluN1 M4 at this helix turn is M560, located three positions upstream and on a different face, whose side chain contacts Phe810 and Phe817 of GluN1. When the closed and open models are superposed on the transmembrane domain, the C-terminal half of M1 differs appreciably between them, and the displacement of the Cα rises steeply across this residue, from 0.5 Å at M560 to 4.7 Å at residue 566. Val563 therefore sits at the pivot of this movement. Although the substitution by a leucine residue maintains some properties of the original amino acid (preserved hydrophobicity, lack of steric conflict, normal residues interaction), the amino acid change alters two properties that matter at a pivot: i) lengthening of the side chain and increase of the surface presented to the bilayer, likely holding this turn of the helix more firmly at a given depth and tilt, and ii) replacement of a β-branched residue, which would be expected to straighten and stiffen the bend locally. Both act in the same direction, so that the hinge would be expected to flex less readily. Experimental characterization of this variant showed that surface expression was not affected (92% of wildtype; Fig 3A), excluding any contribution of impaired folding or trafficking. Peak current amplitude was drastically reduced (4% compared to wildtype NMDARs; Fig. 3B,C) and, consequently, the changes observed in kinetic parameters were considered residual. The variant results therefore into a severe loss of function, with mutant receptors reaching the membrane open rarely and desensitizing slowly and incompletely, as expected if the hinge about which M1 moves has been made harder to bend.

#### GluN2A-Trp606Arg

W606 lies within M2 of GluN2A, the re-entrant loop lining ion permeation, although its side chain is oriented away from the pore and toward the adjacent GluN1 subunit (Figs. 1,2). According to our structural models, the indole ring stacks against the guanidinium group of the arginine residue GluN1-R630 (M3 helix), the two groups approaching each other in both the closed and the open conformations. Since M2 forms the selectivity filter and M3 of GluN1 carries the SYTANLAAF motif that constitutes the channel gate, this interaction acts as a staple fixing the relative position of these two elements. Substitution by arginine transforms the molecular attraction into amino acid residues repulsion, with the additional energetic cost of burying a charged group in a membrane environment. In agreement with this structural instability, cell surface expression analysis revealed a strong statistically significant reduction (17% compared to wildtype receptors; Fig. 3A). Further, in agreement with the structural model predicting a molecular repulsion displacing the GluN1-M3 loop from GluN2A-M2 loop and thereby perturb channel gating, electrophysiological recordings showed negligible NMDAR-mediated currents (peak current amplitude reduced to 1% of the wildtype current; Fig. 3B,C), with residual currents too small for steady-state, desensitization or deactivation parameters determination. Overall, the surface trafficking deficits and the channel gating strong defects, allow to classify this variant as a severe loss of function.

#### GluN2A-Ser644Cys

Ser644 residue is located within the SYTANLAAF motif of GluN2A subunit, which lies at the extracellular end of M3 and forms the bundle crossing that constitutes NMDAR channel gate (Figs. 1,2). Ser644 hydrogen-bonds to the backbone of M3 itself. In the closed conformation, Ser644 makes a single hydrogen bond to the carbonyl of Ile640. In the open conformation it hydrogen-bonds to the carbonyls of Ile640 and Phe641 and to the amide of Tyr645. Ser644 appears to hold the geometry that the bundle crossing adopts once the gate is open. Substitution by cysteine keeps only the contact with Ile640, and keeps it as a weaker hydrogen bond, losing the other two interactions. Therefore, the structural predictive model does not indicate a gating blockade, but rather an unstable open-state geometry, decreasing the open probability and/or favouring the desensitization / deactivation of the mutant receptor, resulting in a loss of function. Experimentally, surface expression analysis showed no significant receptor levels at the cell surface (60% compared to wildtype). In contrast, electrophysiological recordings showed a dramatic reduction of the NMDAR-mediated currents, with a peak current amplitude reduced to 10% of the wildtype currents (Fig. 3B,C) that correlates with the predicted structural alterations of channel gating and altogether strongly support a loss of function of the mutant receptor.

#### GluN2A-Gly664Ser

G664 lies in the linker that connects the M3 helix to the S2 lobe of the ligand-binding domain of GluN2A (Figs. 1,2), one of the elements that transmit closure of the ligand-binding domain to the transmembrane region and thereby drive opening of the channel gate. Glycine residues are common at such positions because, lacking a side chain, they provide the flexibility that these connecting segments require. Substitution by serine breaks this flexibility and introduces hydrogen-bonds to the backbone of residues Ser666 and Asp667. The mutant side chain therefore stitches the linker to its own backbone, and the predicted consequence is a segment that is actively held rather than flexible, so that the transmission of the conformational change should be less efficient in both directions, making the channel harder to open and slower to close, while leaving the folding and delivery of the receptor unaffected. The functional data correspond closely to this prediction. Indeed, surface expression was not altered (Fig. 3A), confirming that assembly and trafficking are not compromised. Peak current amplitude was reduced to 31%, a moderate deficit clearly distinct from the near-abolition of current produced by substitutions at the gate or within the pore region, and deactivation was prolonged to 169% of wildtype, whereas desensitization (85%) and the steady-state current (94%) were not significantly altered (Fig. 3B,C). The two changes that were observed therefore act in opposite directions with respect to charge transfer. Taken together, these results describe a receptor that is correctly assembled and delivered but in which the coupling between agonist binding and channel opening is less efficient in both directions, consistent with a loss of flexibility in a linker whose function is to transmit, rather than to generate, the conformational change. In summary, this amino acid substitution functionally exhibits a moderate loss of function (decreased current amplitude), together with a small component of a gain-of-function (slower deactivation rate), overall suggesting a mild likely loss of function mutant NMDAR.

### *GRIN2B* Variants

We next investigated four *de novo GRIN2B* missense variants encoding amino acid substitutions in the GluN2B subunit of the NMDAR (Figs. 1, 4). To establish their functional consequences, we applied the same experimental and computational approaches used for *GRIN2A* variants, combining structural modeling with measurements of receptor surface expression and electrophysiological properties. This strategy enabled us to identify alterations in receptor function, distinguish potential defects in membrane expression from changes in channel activity, and investigate the structural mechanisms underlying variant-specific functional phenotypes.

#### GluN2B-Gly603Asp

G603 lies at the start of the M2 re-entrant loop of GluN2B, the segment lining ion permeation pathway and carrying the selectivity filter (Figs. 1, 4). Glycine residues are typically found at these topological domains because of the lack of side chain, allowing the sharp turn required by the re-entrant loop, in order to enter the membrane and fold back on itself. Accordingly, glycine substitution by aspartate produces two effects. First, the appearance of a side chain compromises the local flexibility of the loop and. Second, the change introduces a negative charge at the start of the loop, which in the closed model reaches across to an arginine of the neighbouring GluN1 subunit and forms a link between the two subunits that does not exist in the wild-type receptor, while remaining largely exposed. The loop is therefore both stiffened and tethered to its neighbour, and the architecture of the channel is expected to be affected, rather than agonist binding or ligand-binding domain and channel gate coupling. Both consequences predicted by this model were further validated along the experimental studies. According to the predicted impact of such a structural distortion, and recognised in part prior to the receptor docking to the cell surface, mutant NMDAR surface expression was reduced to 27% (Fig. 5A). Further, receptors delivered should present a pore unable to adopt the conformation required for opening. In line with this prediction, current peak amplitude was reduced to 3%, with residual currents too small for any kinetic parameter to be determined (Fig. 5B,C). Since the loss of surface receptors is about two-fold while the loss of current is more than thirty-fold, the greater part of the defect lies in receptors that reach the membrane and cannot open, overall resulting in a loss of function.

**Figure 4.**
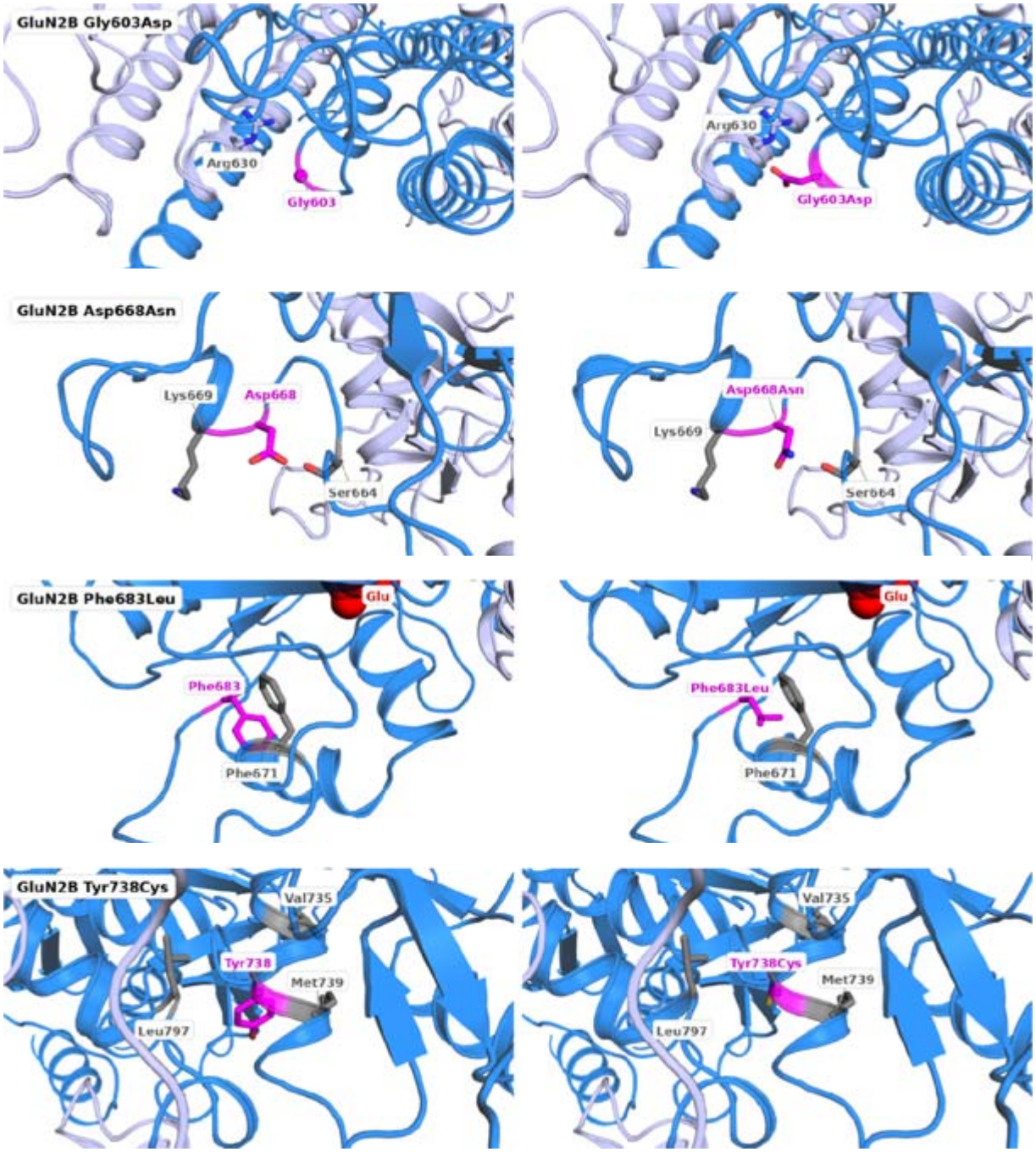
Structural models of *de novo* missense GluN2B variants. Molecular models of diheteromeric GluN1/GluN2B receptors showing amino acid substitutions local topology. *Left panels*, wildtype NMDA receptor topological domain surrounding the amino acid of origin; *Right panels*, NMDAR topological domain surrounding the amino acid substitution. Within each pair of models, the conformation (open conformation, “open”; closed conformation, “closed”) depicted was selected to illustrate the structural impact of the different *GRIN* variants. For each pair of panels, the orientation, zoom and clipping are identical, allowing direct comparison between wildtype and mutant topological domains changes. Rows (top to bottom): Gly603Asp (closed), Asp668Asn (closed), Phe683Leu (closed) and Tyr738Cys (open). GluN1 subunits are shown in light blue and GluN2B subunits in marine blue, as cartoons. Side chains are displayed as sticks coloured by element (oxygen red, nitrogen blue, sulfur yellow), with magenta carbon atoms at the variant position and grey carbon atoms for the surrounding GluN2B residues; the GluN1 residue Arg630, shown for Gly603Asp, keeps the light blue of its subunit. Glycine 603, which has no side chain, is marked by a magenta sphere on its Cα atom. Bound ligands are shown as spheres: glutamate in red, glycine in yellow and Mg^²⁺^ in green. Labels use the same colours as the atoms they identify.

**Figure 5.**
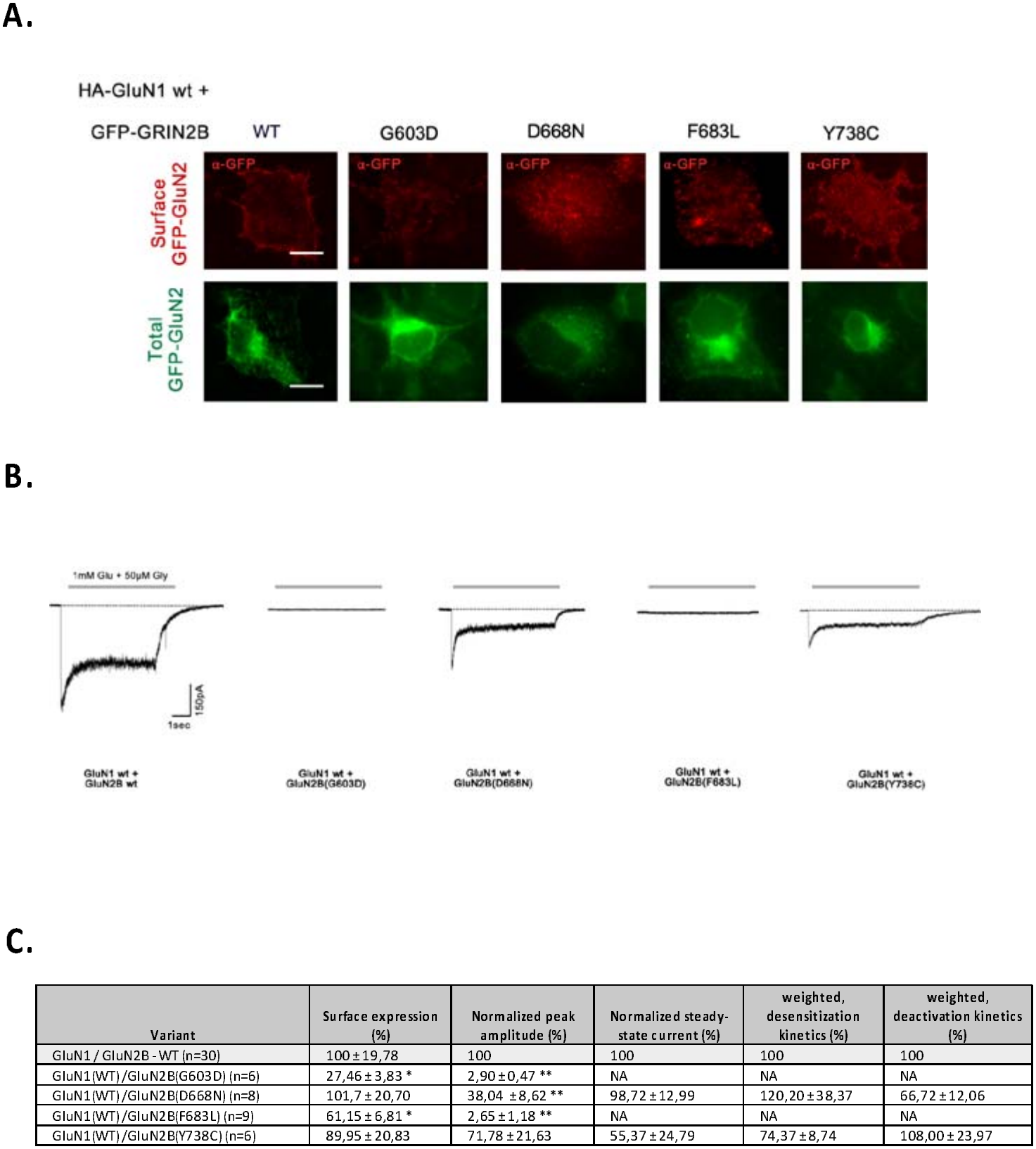
Experimental functional annotation of *de novo GRIN2B* missense variants. **A**, Representative images of immunofluorescence detection of surface trafficking of GluN2B genetic variants. Transfected COS-7 cells heterologously expressing GFP-GluN2B subunits (green channel, intracellular expression) were immunostained and surface expression of mutant GluN2B labeled (red channel). **B**, Representative electrophysiological traces of NMDAR-mediated currents in HEK-293T cells transfected with wildtype GluN1 and mutant GluN2B. **C**, Summary of functional annotations of *GRIN2B* missense variants. Data representing relative (compared to wildtype receptors) mean +/-SEM. ns, non-significant statistical difference; * P < 0.05, ** P < 0.01, *** P < 0.001; ND, not detectable; NA, not assigned.

#### GluN2B-Asp668Asn

D668 lies in the linker connecting the M3 domain to the S2 lobe of the GluN2B ligand-binding domain, a segment transmitting the ligand-binding domain closure to the channel (Figs. 1, 4). D668 residue is critical for binding to the juxtaposed amino acid backbone and to S664 backbone and side chain, stitching the segment to itself. Substitution by asparagine changes neither the size nor the shape of the side chain appreciably and removes only its charge, but this electric shift is enough to weaken the segment arrangement, losing the remaining contacts and abolishing the interaction with S664 side chain. Consequently, the linker is less firmly held, and the transmission of the conformational change to the channel is expected to be less efficient, with no biogenic effects on NMDAR surface delivery. In agreement with the structural model, no changes on surface expression were detected (Fig. 5A), indicating proper subunits assembly and preserved trafficking. In contrast, the peak amplitude of mutant channels was significantly reduced to 38%, compared to wildtype receptors (Fig. 5B,C). Mutant receptor kinetics also showed a faster deactivation rate (67%, not statistically significant), in agreement with the structural model predicting a less stable active conformation, while desensitization rate and the steady-state current were unaltered. The established defect is therefore with reduced opening and a faster closure, overall leading to a loss of function of the mutant receptor.

#### GluN2B-Phe683Leu

F683 lies in the S2 lobe of the ligand-binding domain of GluN2B, in the region connecting the glutamate-binding site to the linker leading to the transmembrane domain (Figs. 1, 4). In the molecular models, F683 aromatic ring faces the F671 ring of the same subunit, and the side chain is completely buried in all channel conformations. Substitution by leucine keeps the position filled and buried, but the leucine residue cannot reproduce a stacking interaction, and consequently the contact is lost. Therefore, this change results in a loss of a local anchor, without opening a cavity. Since this linker domain is crucial to transduce agonist binding into channel opening, the transmission of this movement is expected to be interrupted. Functional data revealed that mutant receptors are almost silent. Indeed, the relative decrease of surface channel levels (61%) was accompanied by negligible NMDAR-mediated currents (3%) and not assessable kinetic parameters (Fig. 5). In summary, this *GRIN2B* variant results in a severe loss of function.

#### GluN2B-Tyr738Cys

Y738 lies in the S2 lobe of the ligand-binding domain of GluN2B facing the GluN1 subunit (Figs. 1, 4). In all investigated channel state conformations, the nearest GluN1 residue is too far for interaction, and every neighbour of the side chain belongs to GluN2B itself. Substitution by cysteine increases the buried position without disrupting any interaction, so the models predict no effect on the stability of the interface between subunits. Functionally, the lack of significant effects was also detected. Indeed, this amino acid substitution do neither affected surface expression (90%) nor biophysical properties of mutant receptors (peak amplitude: 72%; desensitization rate: 74%; deactivation rate: 108%; steady-state current 55%) (Fig. 5). This variant is therefore assigned as a variant with uncertain significance, with neither a structural nor a functional effect demonstrated under our experimental conditions.

### GRIN1-Asp658Tyr variant

Finally, we investigated a *de novo GRIN1* missense variant affecting the GluN1 subunit, an obligatory component of heterotetrameric NMDARs (Figs. 1, 6). Given the incorporation of two GluN1 subunits into each receptor, we explored the functional consequences of this variant in a gene-dosage context, considering different proportions of wild-type and mutant GluN1 subunits. Furthermore, to assess whether its functional impact depends on NMDAR subunit composition, we characterized the variant in combination with either GluN2A or GluN2B subunits. Using an integrated approach combining structural modeling, receptor surface expression, and electrophysiological characterization, we aimed to determine how mutant GluN1 dosage and GluN2 subunit identity influence receptor function and contribute to the resulting functional phenotype.

D658 residue lies within the M3 helix of GluN1, immediately downstream of the conserved SYTANLAAF gating motif. Because GluN1 contributes two copies to every receptor and assembles with either GluN2A or GluN2B, a substitution at this position can be stoichiometrically present in one or two GluN1 subunits, as well as the possibility to form diheteromeric GluN1-GluN2A and GluN1-GluN2B receptors. The variant was therefore modelled and functionally assessed in both GluN2 subunit combinations as well as in the homozygous and the heterozygous condition. In all models, the substituted residue faces away from the ion-conducting pore, indicating that tyrosine residue presence cannot occlude the channel pore. However, the substitution induces a rearrangement of the M3 helix relative to its neighbouring helices, with the extent of this change varying according to the receptor subunit composition. In the GluN1/GluN2B models, the wild-type residue is anchored in the closed state by a salt bridge with an arginine of the same subunit; the tyrosine cannot make this contact and instead packs against the residues that follow it in M3 and reaches a nearby threonine. In the GluN1/GluN2A models the wild-type residue makes no close contacts at all, and the tyrosine change creates new polar contacts in the open state that tie M3 to the pre-M1 region. In both cases, the substitution is predicted to favor an M3 conformation that reduces the likelihood of the channel gate returning to its resting state, rather than causing pore narrowing that would impede ion flow.

Notably, the functional data are consistent with the structural predictions, showing effects in the same direction in the different receptor backgrounds. In GluN1-GluN2A diheteromeric receptors, the fully substituted receptor displayed a severe reduction in peak current amplitude (9% of wildtype), despite showing no significant alterations of surface expression (Fig. 7). The extremely low residual currents precluded reliable quantification of deactivation, desensitization, and steady-state current, and these parameters were consequently not considered in the functional analysis. In diheteromeric GluN1/GluN2B receptors, the substitution caused a less pronounced reduction in peak current amplitude (16% of wildtype), with largely preserved surface expression (Fig. 7). Although changes in deactivation (146%) and steady-state current (180%) were observed, their interpretation is limited by the very low residual currents, which compromise the reliability of kinetic measurements. Overall, these findings suggest that the GluN2 subunit modulates the severity of the functional impairment produced by this GRIN1 variant, while the direction of the effects remains consistent across receptor backgrounds.

To assess the influence of *GRIN1* variant allelic dosage, we compared receptors containing either one or two mutant GluN1 subunits. In both GluN2A- and GluN2B-containing receptors, the monoallelic condition produced qualitatively similar but attenuated functional alterations compared with receptors carrying two mutant GluN1 subunits. Specifically, peak current amplitudes were reduced to 36% and 37% of wildtype in GluN2A- and GluN2B-containing receptors, respectively (Fig. 7B,C). Surface expression remained largely unaffected in both receptor backgrounds. These findings indicate that the severity of the functional impairment depends on GRIN1 variant allelic dosage, with a single mutant GluN1 subunit producing a milder phenotype than two mutant copies, irrespective of the GluN2 subunit composition. Overall, these findings demonstrate that the functional consequences of the *GRIN1* variant depend on both mutant GluN1 subunit dosage and GluN2 subunit identity. Although the magnitude of impairment differed between receptor backgrounds, incorporation of a single mutant GluN1 subunit consistently resulted in a milder phenotype than incorporation of two mutant copies.

**Figure 6.**
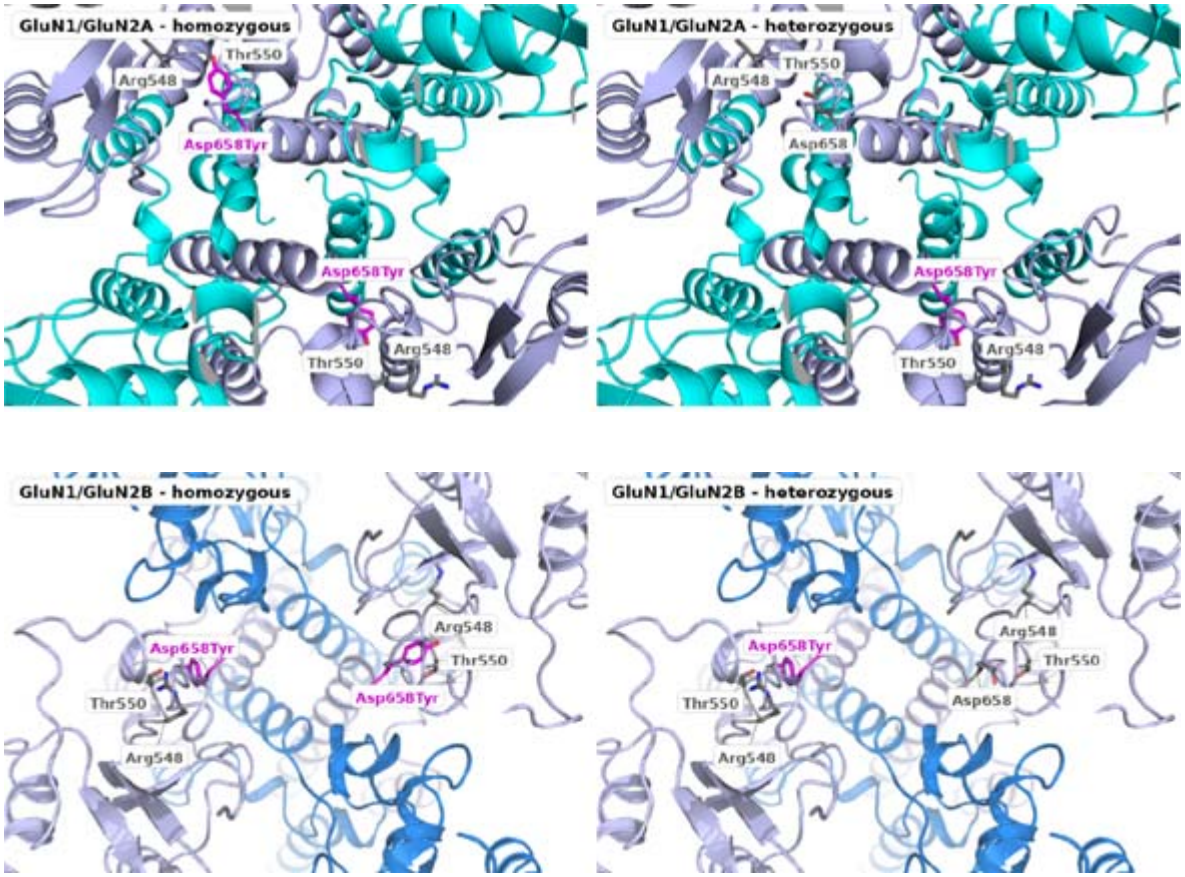
Structural models of the GluN1-Asp658Tyr variant in different NMDAR subtypes. The variant was modelled in diheteromeric GluN1/GluN2A and GluN1/GluN2B structures, as well as in different *GRIN1* gene dosage (mutant/wildtype) contexts. *Top*, GluN1/GluN2A diheteromeric models; *Bottom*, GluN1/GluN2B diheteromeric models. *Left*, biallelic GRIN1-Asp658Tyr-containing NMDAR models; *Right*, Monoallelic (heterozygous) GRIN1-Asp658Tyr-containing NMDAR models. All four models are shown in the closed conformation, viewed down the channel axis with the two GluN1 copies facing each other. GluN1 subunits are shown in light blue, GluN2A in cyan and GluN2B in marine blue, as cartoons. Residue 658 is displayed as sticks coloured by element, with magenta carbon atoms for the mutant Tyr658 and grey carbon atoms for the wild-type Asp658; labels follow the same code.

**Figure 7.**
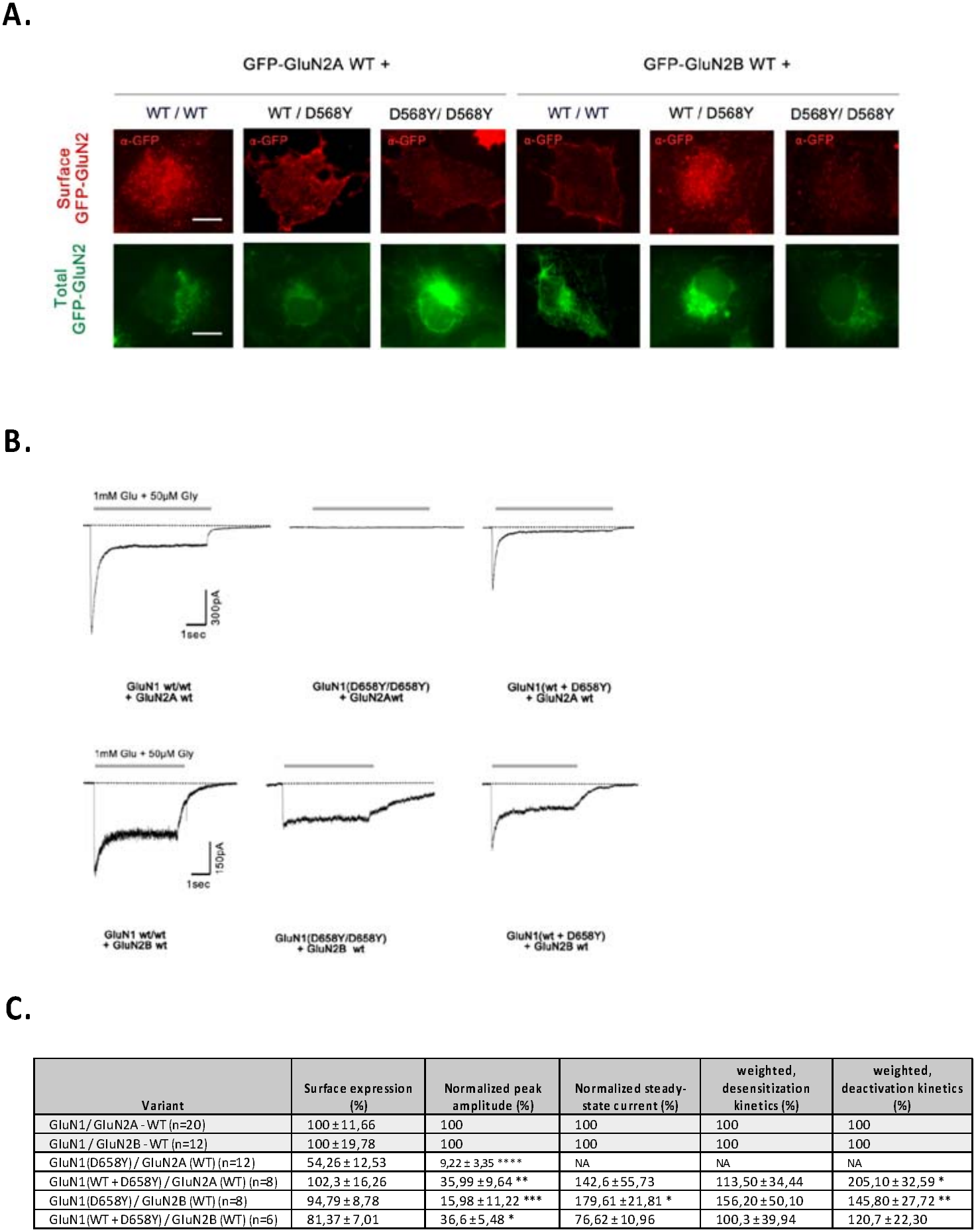
Experimental functional annotation of *de novo* GRIN1-Asp658Tyr missense variant. **A**, Representative images of immunofluorescence detection of surface trafficking of GRIN1-Asp658Tyr genetic variant. Transfected COS-7 cells heterologously expressing GluN1-Asp658Tyr (biallelic or monoallelic, the latter in combination with wildtype GluN1) and GFP-GluN2A or GFP-GluN2B subunit (green channel, intracellular expression) were immunostained and surface expression of GluN2A or GluN2B labeled (red channel). **B**, Representative electrophysiological traces of NMDAR-mediated currents in HEK-293T cells transfected with wildtype mutant GluN1-Asp658Tyr and wildtype GluN2 subunits. **C**, Summary of functional annotations of GluN1-Asp658Tyr missense variant. Data representing relative (compared to wildtype receptors) mean +/-SEM. ns, non-significant statistical difference; * P < 0.05, ** P < 0.01, *** P < 0.001; ND, not detectable; NA, not assigned.

## DISCUSSION

Functional annotation of disease-associated *GRIN* variants is essential for understanding the molecular mechanisms underlying GRIN-related neurodevelopmental disorders and informing precision-medicine strategies. Increasing evidence indicates that disease-associated GRIN variants exhibit heterogeneous functional alterations that cannot always be adequately described by conventional gain-of-function (GoF) or loss-of-function (LoF) classifications [5,14]. In this study, we combined structural modeling, receptor surface expression measurements, and electrophysiological recordings to characterize *de novo* variants individually affecting GluN2A, GluN2B, or GluN1 subunits. This integrated approach enabled us to distinguish alterations in NMDAR surface recruitment from changes in channel activity and response kinetics, while providing structural insights into variant-specific dysfunction. Furthermore, investigating gene dosage and GluN2 subunit composition impact extended our functional characterization toward a more biologically relevant representation of receptor heterogeneity.

Integrating structural modeling with experimental measurements provides a valuable framework for interpreting the molecular consequences of disease-associated variants. Our analysis of GluN2A variants illustrates how distinct structural perturbations may converge on similar functional outcomes. GluN2A-Cys456Arg is predicted to disrupt a conserved disulfide bond within the ligand-binding domain, potentially compromising structural stability, whereas GluN2A-Trp606Arg affects interactions involved in coupling ligand binding to channel gating. Both variants severely impair receptor activity, although likely through distinct molecular mechanisms. Conversely, GluN2A-Ser554Asn exhibits increased current amplitude, consistent with structural predictions suggesting altered conformational interactions favoring receptor activation. These findings illustrate the value of structural information for interpreting electrophysiological phenotypes.

Our results also emphasize the limitations of binary GoF/LoF classifications. Individual variants may exhibit concurrent alterations in current amplitude, desensitization, and deactivation, potentially producing opposing effects on receptor-mediated signaling. For instance, GluN2A-Ser644Cys markedly reduces peak current amplitude while prolonging deactivation and modifying desensitization kinetics. Although reduced peak responses suggest impaired receptor activity, slower deactivation may extend current duration and potentially influence total charge transfer. Thus, the overall functional consequences cannot necessarily be inferred from individual electrophysiological parameters. Moreover, combining electrophysiology with surface expression measurements helps distinguish defects in receptor membrane availability from alterations in the intrinsic activity of membrane-expressed receptors. This distinction is particularly relevant for mechanistic interpretation and therapeutic stratification, as reduced macroscopic currents may arise from different molecular defects.

Beyond the parameters examined here, complementary approaches developed by other groups have expanded the functional and pharmacological characterization of disease-associated NMDAR variants. In particular, studies by Traynelis and colleagues have extensively investigated alterations in glutamate and glycine potency, proton sensitivity, voltage-dependent Mg² blockade, channel gating, and pharmacological responsiveness. These properties are critical determinants of NMDAR signaling and may reveal functional abnormalities not captured by macroscopic current measurements alone. For example, variants affecting the pore-forming M2 region can substantially reduce Mg² inhibition and modify sensitivity to clinically available channel blockers, including memantine, dextromethorphan, and ketamine [15]. Similarly, studies investigating positive allosteric modulators have demonstrated variant-dependent pharmacological rescue of receptors displaying LoF-associated phenotypes [16]. These investigations complement our approach, which focuses on integrating structural interpretation, receptor surface expression, and electrophysiological properties to establish the principal functional consequences of individual variants. Together, these strategies contribute to a multidimensional framework for mutant NMDAR functional annotation.

An additional novel contribution of our study is the investigation of GluN1-Asp658Tyr under different gene-dosage conditions and in combination with either GluN2A or GluN2B subunits. Since NMDARs obligatorily incorporate two GluN1 subunits, heterozygous *GRIN1* variants may generate heterogeneous receptor populations containing different combinations of wild-type and mutant GluN1. Under biallelic mutant GRIN1 expression, peak current amplitudes were drastically reduced in both GluN2A- and GluN2B-containing receptors. Interestingly, co-expression of wild-type and mutant GluN1 partially attenuated these deficits, indicating that wildtype GluN1 subunit partially preserves receptor activity, although substantial impairment persists under heterozygous-like conditions. Further, the comparison between diheteromeric NMDAR subtypes showed that GluN2 subunit identity influences the functional consequences of GluN1 substitutions, which is consistent with the established contribution of receptor composition to NMDAR gating and pharmacological properties [17], further illustrating the limitations of binary functional classifications based on unitary NMDAR subtype / allelic dose models of mutant NMDAR.

The heterologous expression systems used in our study provide a robust, controlled platform for characterizing the molecular consequences of *GRIN* variants, enabling systematic comparisons of receptor biophysical properties, surface expression, and pharmacological responses [18]. However, native NMDAR function is influenced by the neuronal spatiotemporal and intrinsic context. Therefore, primary neuronal cultures expressing *GRIN* variants offer a more physiological context for investigating receptor trafficking and synaptic function [19]. Nevertheless, interspecies differences and endogenous wild-type NMDAR expression complicate the control of receptor composition, abundance, and surface density. More recently, human induced pluripotent stem cell (hiPSC)-derived neurons have emerged as an alternative approach that preserves human genetic backgrounds and endogenous gene regulation, enabling the investigation of variant effects on neuronal maturation, synaptic transmission, and network activity [20,21]. Despite these important advantages, hIPSC-associated large cost is an important limitation for high-throughput functional stratification studies, as well as hIPSC intrinsic limitations (differentiation variability, cellular heterogeneity, and incomplete neuronal maturation) that can limit experimental reproducibility and mechanistic interpretation. Accordingly, recombinant systems and neuronal models should be considered complementary rather than hierarchically ranked approaches, each addressing distinct biological questions. Their integration can provide a more comprehensive understanding of the molecular and cellular consequences of *GRIN* variants [5].

From a translational perspective, the functional diversity of *GRIN* variants impact identified in this study reinforces the importance of variant-specific characterization before considering targeted pharmacological interventions. Although GoF/LoF classifications provide an initial framework for selecting NMDAR modulators, therapeutic strategies should account for the broader functional phenotype, including receptor kinetics, membrane expression, gene dosage, subunit composition, and pharmacological sensitivity. Previous studies have demonstrated that disease-associated variants may exhibit markedly different responses to NMDAR modulators, emphasizing the importance of mechanism-based pharmacological evaluation [15]. Structural modeling may further contribute to identifying molecular mechanisms potentially amenable to pharmacological modulation, considering both NMDAR subtypes diversity and the different activation states, although keeping in mind that therapeutic efficacy may depend on developmental stage, neuronal circuit organization, and additional physiological factors.

In conclusion, our findings support an integrated framework for the functional stratification of *de novo GRIN* variants combining structural modeling, electrophysiological characterization, and receptor surface expression analyses. Incorporating mutant allele gene dosage and NMDAR subtypes further reveals the importance of receptor heterogeneity in shaping variant-specific dysfunction. Together with complementary pharmacological and neuronal approaches, this strategy contributes to a more comprehensive understanding of NMDAR dysfunction and provides a mechanistic foundation for developing precision-medicine strategies for GRIN-related neurodevelopmental disorders.

## ACKNOWLEDGEMENTS

XA and MO are supported by ISCIII, co-funded by European Regional Development Fund (ERDF), a way to build Europe (grants PI22/00515, PI25/00568, PCI25/00071), ERDERA Program (JTC25/099), Fundació La Marató TV3 (Project N. 607/C/2022), and FEDER (AI-2023-038); XA is supported by María de Maeztu Unit of Excellence (CEX2021-001159), Institute of Neurosciences of the University of Barcelona, Ministry of Science, Innovation, and Universities. AGC is supported by PI24/00469 “Instituto de Salud Carlos III (ISCIII)” and “Fondo Europeo de Desarrollo Regional (FEDER)”. AR-B and SS are supported by AGAUR FI SDUR grants (2025 FISDU-00364 and 2024 FISDU-00156, respectively), cofunded by Plus European Funds.

